# Blood‑stable modified forms of the peptide inhibitor of sortase A of *Staphylococcus aureus*

**DOI:** 10.64898/2026.12.13.773487

**Authors:** E.S. Kropotova, M.G. Petukhov, E.M. Gordina, S.A. Bozhkova, M.I. Mosevitsky

## Abstract

*Staphylococcus aureus* infections cause a range of diseases, including severe, life-threatening conditions such as meningitis, pneumonia, and sepsis. At the same time, these bacteria are developing resistance to the antibiotics currently used for treatment. Therefore, there is an urgent need to develop new therapeutic agents to combat *Staphylococcus aureus*. A promising protein target is Sortase A — a transmembrane proteolytic enzyme (transpeptidase) found in staphylococci that facilitates the formation of bacterial biofilms in human tissues. The peptide LPRDA has been shown to be an effective inhibitor of Sortase A. However, achieving a therapeutic effect requires high doses of the peptide, which limits its potential for practical clinical application. To protect this peptide from peptidases, we have used a previously discovered stability of peptide bonds involving beta-alanine (βA) residue. Three modified versions of the peptide were synthesized: βA-LPRDA-βA, βA-LPRD-βA, and βA-LPRDA-NH2. Molecular modeling and protein-ligand docking methods indicated that these modified forms are capable of effectively binding to the active site of the Sortase A enzyme. It was also shown, that these stable forms of the LPRDA peptide retain the ability to reduce the size of *Staphylococcus aureus* biofilms. Thus, the modified LPRDA-based peptides are promising candidates for the treatment of infections caused by *Staphylococcus aureus*.

## Introduction

Staphylococcus aureus is the most common cause of diseases affecting various human organs and possesses high pathogenic potential (1). Over the past decades, a significant increase in the number of bacteria with resistance to antibacterial drugs (antibiotics) has been recorded (2). *S. aureus* cells have the ability to attach to various abiotic and biotic substrates, which leads to the formation of a mature biofilm. Biofilm formation shields bacteria from both host immune defenses and antimicrobial agents (3).

The adhesion of a bacterial cell to host cells or the extracellular matrix precedes asymptomatic colonization and the development of an infectious process. These processes involve the Sortase A (SrtA) enzyme present in staphylococci. Sortase A is a transmembrane proteolytic enzyme (transpeptidase) whose active site is located on the outer side of the bacterial cell wall. Sortase A is a key element of most gram-positive bacteria. It cleaves proteins protruding from the bacterial surface at the C-terminal “signal” site LPXTG (X is any amino acid). The cleavage occurs at the T-G bond. The resulting C-terminal ends of the proteins are anchored to the bacterial surface structures. These proteins ensure the binding of the bacterium to the host cell. They also influence the formation of the exosaccharide film (biofilm), which protects bacteria from antibiotics (4,5,6). From the above, it is clear that the pathogenicity of *S. aureus* can be reduced by suppressing the activity of Sortase A. Indeed, it has been shown that inhibition of Sortase A by various natural and synthetic compounds significantly weakens the virulence of *S. aureus* both in vitro and in vivo (7,8).

Peptide modifications of the signal sequence described above can be found among Sortase A inhibitors. Although the inhibitors interact with the active site of Sortase A, they are not its substrate, as they do not contain the T-G bond, which Sortase A breaks. The inhibitory peptides suppress its activity, which results in a decrease in the pathogenicity of the bacterium (9). In order to design a peptide inhibitor that effectively block the Sortase A activity, the molecular docking was used (5,10). The LPRDA peptide, which reduces the pathogenic potential of *S. aureus*, was proposed as an effective inhibitor of Sortase A (5). However, experiments on animals (mice) have shown that high doses of this peptide are required to achieve a therapeutic effect, which rules out the possibility of its use in medicine. (5,11). This is due to rapid peptide degradation by peptidases. This danger is well recognized, and many authors who developed their own versions of medicinal peptides included elements in their designs that hindered peptidases (d-amino acid, cysteine for cyclization, C-terminal amidation, N-terminal acetylation, and others) designed to protect the peptide from peptidases (12,13). However, as far as we know, none of these peptides has yet been used as a medicine, probably, due to harmful side effects. We have previously shown that peptidases acting in the body’s tissues are not capable of effectively breaking down a peptide bond if it involves the amino acid beta-alanine (βA, βAla) (14,15). This was used to create protected (stable) modifications of the endogenous analgesic neuropeptide enkephalin. In a suspension of isolated axonal terminals of neurons (synaptosomes), which models the extracellular environment of the brain, the modified forms of the peptide proved to be an order of magnitude more stable than the original enkephalin. A corresponding result was obtained in experiments on animals (rats), and a number of modified forms fully retained their biological efficacy (16). Although beta-alanine is non-proteinogenic amino acid, it is produced in humans as a component of the dipeptide carnosine (17).

In this study, stable in blood modifications of the LPRDA peptide were used. In experiments, using computer modeling with molecular docking, the stable modifications of the LPRDA peptide inhibitor demonstrated high energetic affinity with the active site of Sortase A. The biological studies conducted indicate that the modified forms retain the ability to effectively reduce the pathogenicity of *S. aureus* strains.

## Materials and methods

Peptides (purity >95%) were ordered from the company Vecton (Saint Petersburg, Russia). Thin-layer chromatography (tlc) plates were purchased from Merck.

### Testing the peptide resistance to peptidases in blood

To portions of 80 μl of blood (rat), the basic peptide LPRDA (control) or its modified form was added to a concentration of 1.5 mM. These preparations were incubated at 37°C with periodic sampling (10 μl each). All sets of samples included a sample taken before the start of incubation. All samples stored at 0°C were centrifuged at 10,000 g (at 0°C) for 3 min. The liquid above the sediment was collected and stored at -20°C.

The sample sets were applied to a silica gel-coated plate (20×10 cm) and subjected to thin-layer chromatography in a system selected for the study of each peptide (for LPRDA, ethanol/butanol/ammonia(25%) 13:3:4, for βALPRDßA and βALPRDAßA - ethanol/butanol/ammonia (25%) 6:1:3, for βALPRDA-NH2 ethanol/ammonia(25%) 3:1). After completing the chromatography, the plate was stained with ninhydrin using the standard method: the plate was immersed in a 0.3% ninhydrin solution for 1 minute and then developed by heating at 180°C.

To quantitatively compare the stability of the basic and modified peptides in the sample sets, densitometry was performed on the developed spot of the intact (undamaged) peptide in the sample taken before the start of incubation (d_o_), and on the residual spots of the intact peptide in samples taken at successive time points during incubation at 37°C (d_t_). The measure of peptide stability was the ratio (d_t_/d_o_)×100%, expressed as a percentage.

### Molecular modeling and ligand docking in the active site of Sortase A (SrtA)

Two all-atom models of the three-dimensional structure of Sortase A (SrtA) from *Staphylococcus aureus* (referred to as Model-1 and Model-2) were build based on crystal structures obtained from the Protein Data Bank (PDB) (PDB IDs: 1T2P and 2KID); these structures have significant differences in the region of the active site (18,19). The protein structures were regularized, and their conformational energy within the ECEPP/3 force field was minimized using standard protocols and procedures from the ICM-Pro software package (Molsoft LLC, USA) (20). Using the spatial structure editor for low-molecular-weight organic compounds from the ICM-Pro software package, the spatial structures of four studied peptides were constructed, each in two forms — with charged and neutral N- and C-termini — namely, βALPRDβA, βALPRDAβA, βALPRDA-NH2, and LPRDA (a total of 8 peptides). Docking of these peptides into the active site of SrtA was performed using standard virtual screening algorithms for flexible ligands, with the protein held in a fixed conformation, via the ICM-Pro software suite. To obtain statistically significant data on the resulting peptide–SrtA active site complexes, the docking process for each peptide was repeated 10 times independently for each protein model.

Virtual screening of the peptides under study was performed using the ICMFF force field and the DockScan algorithm (21,22). The calculations involved global optimization of the conformational energy of the entire flexible peptide within the receptor’s force field, using methods of the Monte Carlo energy minimization (20). Molecular docking of the peptides was carried out with maximum thoroughness (Thorough=30), with each run repeated 10 times starting from different random initial conformations of the peptide (23). The resulting SrtA–peptide complexes were ranked in ascending order of their ICM-Score values (i.e., in order of decreasing binding quality) (23). Complexes with the lowest ICM-Score values obtained during the docking process were selected for further analysis. A lower ICM-Score indicates more favorable binding energy for small ligands within the active sites of water-soluble proteins (23,24).

### Evaluation of the effect of peptides on *Staphylococcus aureus* ATCC 29213 biofilm formation

The effect of the peptides under study on *S. aureus* ATCC 29213 biofilm formation was assessed using 96-well polystyrene plates (6). Into four wells of the plate, 200 µL of sterile tryptic soy broth (TSB) supplemented with 4% glucose and containing the test peptide at a concentration of 100 µmol/mL was added, followed by 20 µL of a bacterial culture (10^8^ CFU/mL). The control consisted of 200 µL of TSB supplemented with 4% glucose (without the peptide) and 20 µL of the staphylococcal suspension. The plates were incubated for 24 hours at 37°C. After 24 hours, the wells were washed twice with saline and stained for 20 minutes with a 0.1% aqueous solution of gentian violet. Subsequently, 200 µL of 96% ethanol was added to each well. The biomass of the *S. aureus* biofilms was evaluated by measuring the optical density of the resulting ethanol extracts at 570 nm using a SPECTROstar Nano spectrophotometer (BMG Labtech, Germany).

### Statistics

Statistical analysis was performed using GraphPad Prism 9. The results of experiments evaluating anti-biofilm activity, presented in Figure 4 and Table 2, are shown as mean optical density values with standard deviations (Mean±SD). The data were analyzed using a one-way analysis of variance (ANOVA) followed by Dunnett’s test. P-values <0.05 were considered statistically significant.

## Results

### The creation of modified forms of the LPRDA peptide and testing their stability in the rat blood

Three modified forms of the LPRDA peptide, which inhibits the SorsaA enzyme, were synthesized using the amino acid beta-alanine (βA) to provide protection against peptidases: βALPRDAβA, βALPRDβA, and βALPRDA-NH2. To experimentally verify the theoretical assumption about the increased stability of the modified forms, experiments were conducted to compare their resistance to the action of peptidases with the stability of the LPRDA peptide during incubation in blood (see Materials and Methods). The experimental results presented in Fig. 1 characterize the stability of the basic LPRDA peptide and its modified forms during incubation in blood (rat) at 37 °C

**Fig. 1.**
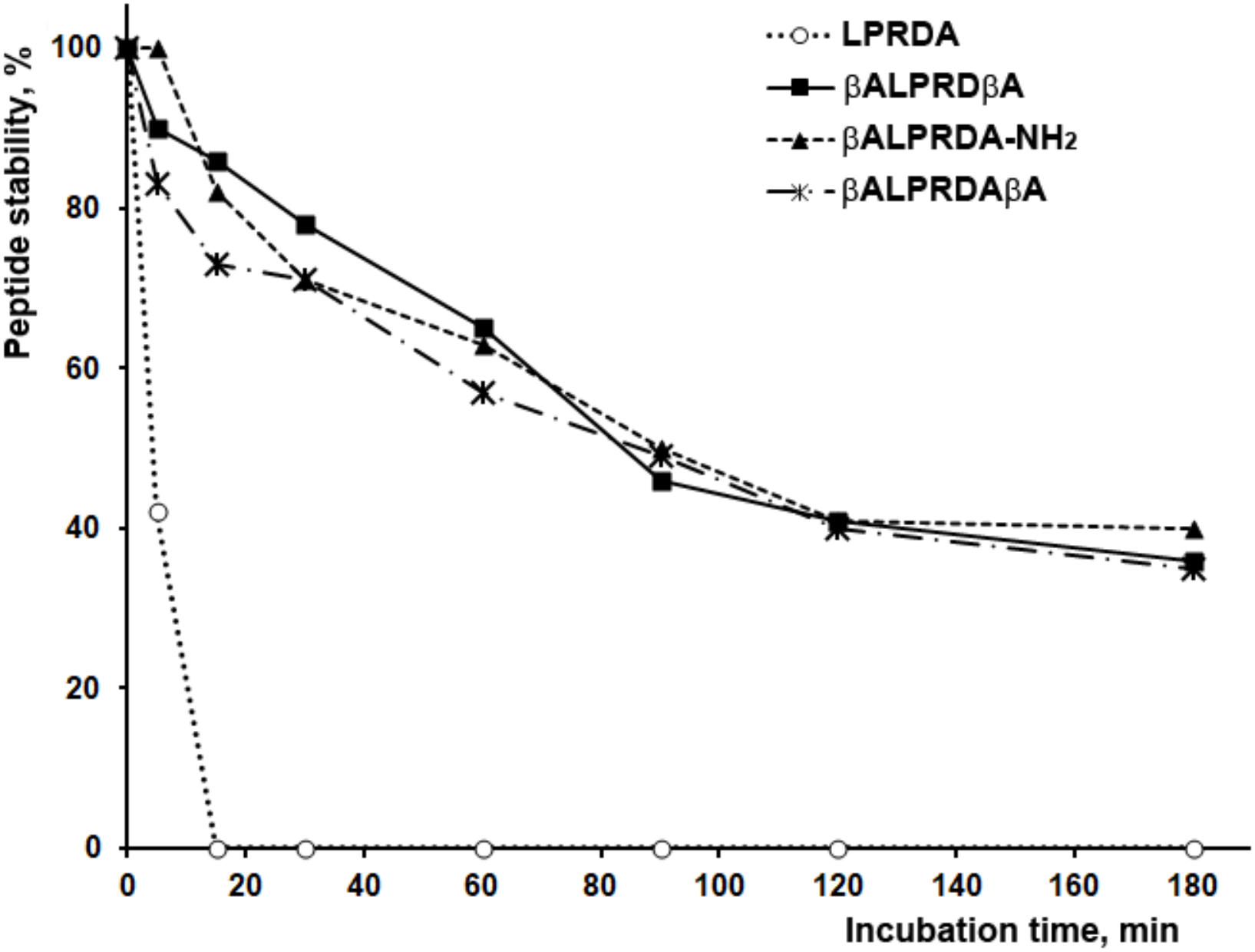
Stability of LPRDA peptides and their modified forms in rat blood.

The data show that, unlike the known LPRDA peptide, the modified peptides demonstrated high resistance to the action of peptidases present in the blood. 15 minutes after the start of the experiment, the full (intact) molecules of the base LPRDA peptide are almost completely depleted, while the modified peptides are still preserved by 70-80%. After 180 minutes of incubation, 30– 40% of the modified peptide molecules remain undamaged, i.e., they are more than an order of magnitude more stable than the LPRDA peptide. This makes it possible to reduce their expected therapeutic dose to a permissible few milligrams.

Thus, modified forms of the antimicrobial peptide LPRDA may serve as effective means of protecting the body from Staphylococcus aureus and related bacteria. However, it is necessary to ensure that the modifications do not interfere with close contact between the peptide and the active site of Sortase A. To address this question, the molecular docking method was used, along with determining the biological efficacy of the studied peptides as Sortase A inhibitors, which is assessed by the reduction in the mass of the bacterial biofilm (5,6).

### Molecular docking of modified peptides in the active site of Sortase A

The Protein Data Bank (PDB) contains two 3D structures of Sortase A (SrtA) from *Staphylococcus aureus*: one in its inactive apo-form (PDB ID: 1T2P) and another in a complex with a calcium ion and a substrate analog bound within the active site (PDB ID: 2KID) (Fig. 2). Analysis of these SrtA structures reveals that the enzyme exhibits high conformational flexibility, undergoing significant structural rearrangements in its active site upon the binding of a ligand and a calcium ion (19). This study also discusses various potential catalytic mechanisms for the enzyme, which involve substantial active-site rearrangements that could influence the binding characteristics of the peptides under investigation. Consequently, in the present work, we utilized the available experimental structural data to perform docking of 8 short peptides into both forms of the enzyme—specifically, into the “closed” (Model-1) and “open” (Model-2) conformations of its active site.

**Fig. 2.**
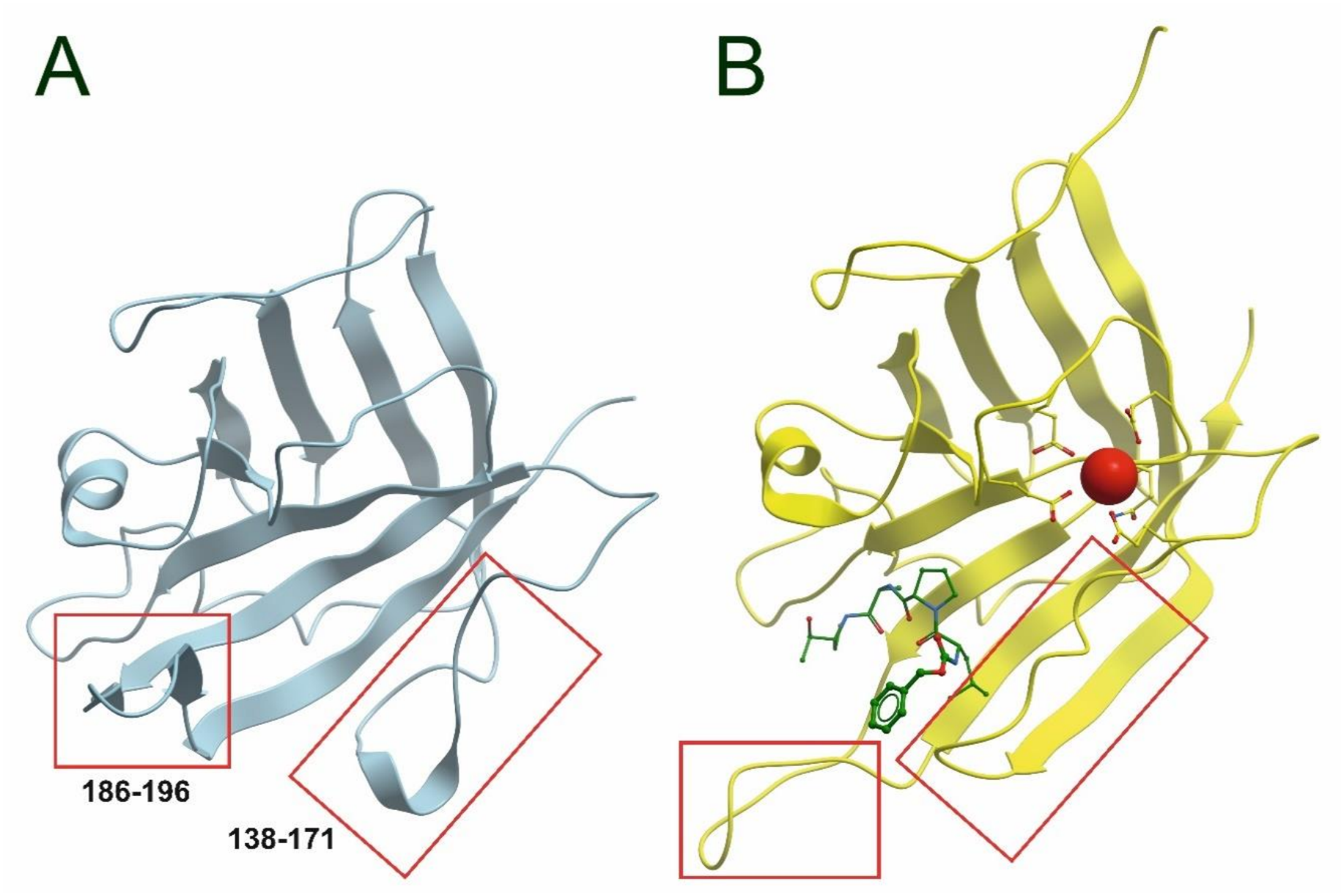
Three-dimensional structures of Sortase A (SrtA) from *S. aureus*. Panel A – Model-1, the structure of SrtA in its apo-form (PDB ID: 1T2P); Panel B – Model-2, the structure of SrtA in complex with a model covalently bound ligand and a Ca^2+^ ion (PDB ID: 2KID). Regions of the active site that undergo conformational changes upon binding to the model ligand are shown within red frames.

Table 1 presents the results of docking the peptides under study—each in two forms, with either charged or neutral N- and C-termini—into two forms of SrtA. The ICM-Score values (see Materials and Methods) characterize the quality of the complex formed between the protein and the respective peptide. A lower score indicates stronger binding of the peptide within the enzyme’s active site (23). In the table, the peptides are arranged in descending order of their affinity for the SrtA active site (Model-1).

**Table 1.** Results of docking the peptides under investigation—in both neutral and charged forms—into the active site of Sortase A (SrtA) from Staphylococcus aureus, using the ICM-Pro software suite.

| **#** | **PEPTIDE** | **Model 1. Best ICM-Score** | **Model 1. Average ICM-score (STD)** | **Model 2. Best ICM-Score** | **Model 1. Average ICM-score (STD)** |
|---|---|---|---|---|---|
| 1 | NH<sub>3</sub><sup>+</sup>-βA-LPRD-βA-COO<sup>-</sup> | -62,71 | -55,92 (4.3) | -60,12 | -56,22 (2,3) |
| 2 | NH<sub>2</sub>-βA-LPRD-βA-COOH | -61,79 | -55,95 (4.1) | -64,18 | -60,33 (2,8) |
| 3 | NH<sub>2</sub>-βA-LPRDA-βA-COOH | -51,80 | -45,53 (3.6) | -57,32 | -54,69 (1,9) |
| 4 | NH<sub>2</sub>-LPRDA-COOH | -51,17 | -48,46 (2.5) | -45,38 | -41,43 (3,8) |
| 5 | NH<sub>3</sub><sup>+</sup>-βA-LPRDA-βA-COO<sup>-</sup> | -50,56 | -46,17 (2.6) | -52,31 | -48,03 (2,3) |
| 6 | NH<sub>2</sub>-βA-LPRDA-CONH<sub>2</sub> | -49,25 | -45,66 (2.8) | -40,54 | -39,28 (1,0) |
| 7 | NH<sub>3</sub><sup>+</sup>-LPRDA-COO<sup>-</sup> | -42,68 | -38,81 (4.7) | -35,90 | -34,45 (1,6) |
| 8 | NH<sub>3</sub><sup>+</sup>-βA-LPRDA-CONH<sub>2</sub> | -40,23 | -39,21 (0.7) | -41,14 | -38,44 (2,4) |

The data presented in Table 1 indicate that the peptide βA-LPRD-βA forms the most stable complex with SrtA, in both its charged and neutral forms. The original (unmodified) peptide LPRDA—which has previously been shown experimentally to act as an SrtA inhibitor both *in vitro* and *in vivo* (5)—ranks only 4th among the tested peptide ligands in Model-1 and 5th in Model-2. According to our calculations, the βA-LPRD-βA peptide exhibits significantly better binding characteristics than LPRDA within both conformations of the SrtA active site. Several other modified forms also outperform LPRDA in this regard. Furthermore, the binding characteristics of the charged and neutral forms of βA-LPRD-βA are virtually identical; in contrast, for LPRDA, the charged forms exhibit significantly poorer binding than the neutral forms. This further enhances the advantages of βA-LPRD-βA over LPRDA with respect to binding within the SrtA active site.

According to the standard recommendations of the ICM-Pro software package docking protocol, the minimum requirements for the binding of low-molecular-weight organic ligands to the active sites of proteins are ICM-Score ≤ -32 (23,24). Therefore, other modified peptides βA-LPRDA-βA and βA-LPRDA-NH2, although they showed poorer binding characteristics with SrtA compared to βA-LPRD-βA, are also capable of binding firmly in the active site of this enzyme. This result indicates the potential for using the modified forms of the LPRDA peptide we have created as stable inhibitors of SrtA activity. In a biological experiment with Staphylococcus aureus, this property should manifest itself in a reduction of the bacterium’s infectivity.

### Suppression of the reference strain *S. aureus* ATCC 29213 biofilm formation by the studied peptides

The study (see Materials and Methods) showed that all the studied peptides significantly reduce the efficiency of biofilm formation by the reference strain S. aureus ATCC 29213. Figure 3 and Table 2 present the assessments of the effect of the studied peptides on S. aureus biofilm formation.

**Table 2.**
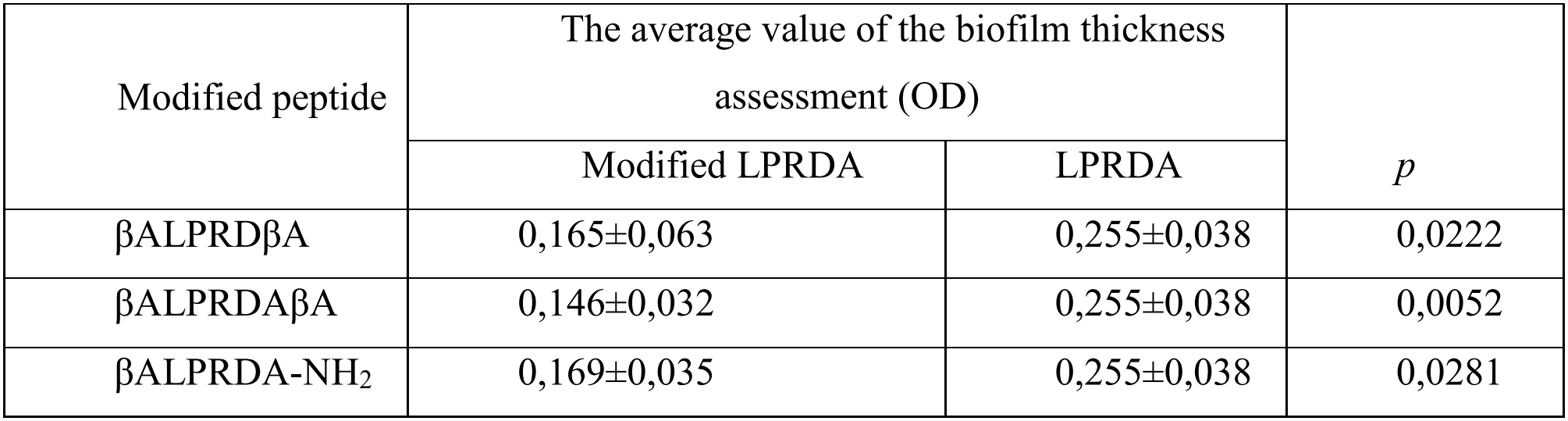
Comparison of quantitative data on the activity of modified peptides and LPRDA against biofilm formation by S. aureus ATCC 29213 (optical density units (OD)).

**Fig. 3.**
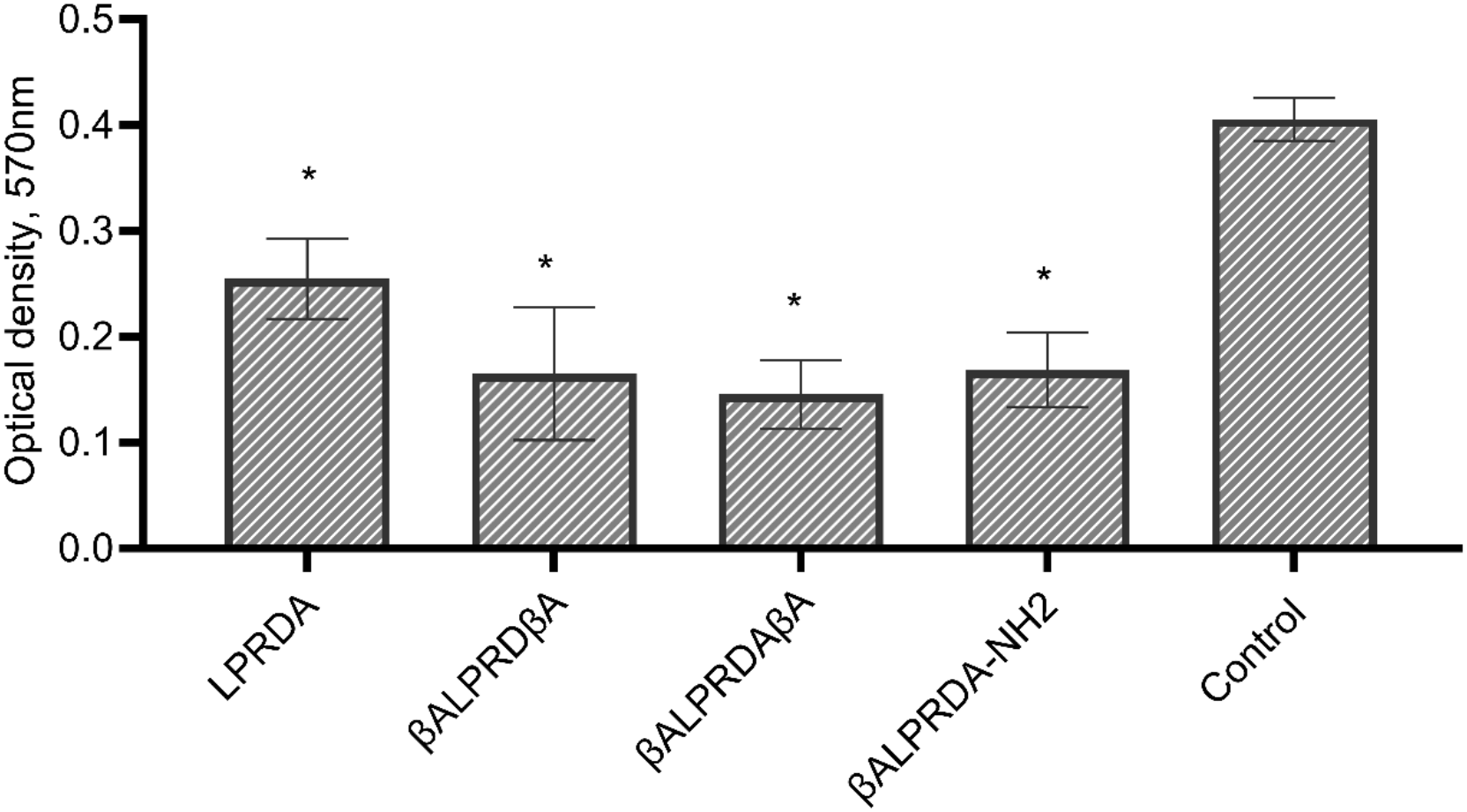
Histograms characterizing the effect of the studied peptides on the formation of S. aureus biofilm. Peptide concentration: 100 micromol/mL. In the control group, only S. aureus was added to the nutrient medium without the addition of peptides. Note: * – p <0.05.

Table 2 presents a quantitative comparison of the antibiofilm activity of modified peptides and the basic LPRDA peptide when they act on S. aureus ATCC 29213 (optical density units, OD).

The data presented in Figure 3 and Table 2 indicate that the modified peptides βALPRDAβA, βALPRDβA, and βALPRDA-NH2 actively inhibit the adhesion of the reference strain of *S. aureus* and, as a result, prevent the formation of a mature microbial biofilm.

## Discussion

Antivirulent therapy is currently considered a promising method for reducing the pathogenicity of bacteria resistant to antibiotics. New drugs capable of performing this function include peptides. However, their use in medicine is often complicated due to their rapid degradation by peptidases when introduced into the body. A number of methods for protecting peptides from degradation by peptidases have been proposed [7 13 Mollica et al., 2006;8 14 Abujubara et al., 2023]. However, these methods have not been implemented in medicine to date, possibly due to harmful side effects.

The method used in this study to protect the peptide from peptidases, involving the use of beta-alanine, has already been applied to create the stable analgesic peptide ModEnk2 based on the endogenous enkephalin peptide [10 16 Kropotova et al., 2020]. In this study, stable modifications (protected from peptidases) of the LPRDA peptide were obtained using beta-alanine modifications.

Previously, in in vitro experiments and on mice, it was shown that the LPRDA peptide is capable to inhibit Sortase A and reduce the pathogenicity of S. aureus [5 Wang et al., 2018]. However, due to the rapid degradation of this peptide after injection into the body, high doses had to be used, which ruled out its use in medicine. The results of molecular docking of stable modifications of the LPRDA peptide showed that they not only do not hinder their binding in the active site of the Sortase but also significantly improve the characteristics of this binding (Table 1).

This result correlates with experimental data with bacteria aimed at determining the effect of the studied peptides on the formation of S. aureus biofilm (Fig. 3, Table 2), which showed that the modified peptides significantly reduce the thickness of the biofilm, indicating their effective suppression of S. aureus adhesion. It is noteworthy that the modified peptides surpass the base peptide LPRDA in suppressing the growth of biofilm thickness.

Overall, the results of this study show that the LPRDA peptide, modified with beta-alanine to protect it from peptidases, has the potential to become an effective antivirulent agent that actively suppresses the infectivity of S. aureus and other types of gram-positive bacteria that produce Sortase A.

## References

1. H. Chen, J. Zhang, Y. He, Z. Lv, Z. Liang, J. Chen, P. Li, J. Liu, H. Yang, A. Tao, X. Liu. Toxins (Basel) 14. 464 (2022)

2. Antimicrobial Resistance Collaborators. Global burden of bacterial antimicrobial resistance in 2019: a systematic analysis. Lancet 399. 629–655 (2022)

3. A. Nasser, M.M.S. Dallal, S. Jahanbakhshi, T. Azimi, L. Nikouei. Curr Pharm Biotechnol. 23. 664–678 (2022)

4. S. Cascioferro, M. Totsika, D. Schillaci. Microbial Pathogenesis 77. 105–112 (2014).

5. J. Wang, H. Li, J. Pan, J. Dong, X. Zhou, X. Niu, X. Deng. Frontiers in Microbiology. 9. 245 (2018)

6. S.A. Bozhkova, E.M. Gordina, D.V. Labutin, K.V. Kudryavtsev. Antibiotics 11. 1836 (2022)

7. K.B. Oh, M.N. Oh, J.G. Kim, D.S. Shin, J. Shin. Appl Microbiol Biotechnol. 70. 102–106 (2006)

8. J. Zhang, H. Liu, K. Zhu, S. Gong, S. Dramsi, Y.T. Wang, et al. Proc Natl Acad Sci. 111. 13517–13522 (2014)

9. J.C.J. Hintzen, H. Abujubara, D. Tietze, A.A. Tietze. Chemistry 30, e202401103 (2024)

10. D.A. Shulga, K.V. Kudryavtsev. Int. J. Mol. Sci. 25. 11279 (2024)

11. S.A. Bozhkova, E.M. Gordina, D.V. Labutin, G.I. Netyl’ko, P.M. Ivantcova, K.V. Kudryavtsev. Int J Mol Sci. 25. 11926 (2024)

12. A. Mollica, P. Davis, S.-W. Ma, F. Porreca, J. Lai, V.J. Hruby. Bioorg Med Chem Lett. 16. 367–372 (2006)

13. H. Abujubara, J.C.J. Hintzen, S. Rahimi, I. Mijakovic, D. Tietze, A.A. Tietze. Chem Sci. 14. 6975–6985 (2023)

14. E.S. Kropotova, M.I. Mosevitsky. Neurochemical Research 41. 2666–2674 (2016)

15. E.S. Kropotova, E. N. Pavlova, S. N. Naryzhny, M. I. Mosevitsky. Biochem Biophys Res Commun 616. 110–114 (2022)

16. E.S. Kropotova, I.S. Ivleva, M.N. Karpenko, M.I. Mosevitsky. Bioorganic & Medicinal Chemistry 28. 115184 (2020)

17. A. Bakardjiev, K. Bauer. Biochemistry (Mosc) 65. 779–782 (2000)

18. Y. Zong, T.W. Bice, H. Ton-That, O. Schneewind, S.V. Narayana. Journal of Biological Chemistry 279. 31383–31389 (2004)

19. N. Suree, C.K. Liew, V.A. Villareal, W. Thieu, E.A. Fadeev, J.J. Clemens, M.E. Jung, R.T. Clubb. Journal of Biological Chemistry 284. 24465–24477 (2009)

20. R. Abagyan, M. Totrov. J Mol Biol. 235. 983–1002 (1994)

21. M.A. Neves, M. Totrov, R. Abagyan. J Comput Aided Mol Des. 26. 675–686 (2012)

22. Y.A. Arnautova, R. Abagyan, M. Totrov. J Chem Theory Comput. 14. 4971–4984 (2018)

23. N. Kolchina, V. Khavinson, N. Linkova, A. Yakimov, D. Baitin, A. Afanasyeva, M. Petukhov. Nucleic Acids Res. 47. 10553–10563 (2019)

24. R. Abagyan, A. Orry, E. Raush, M. Totrov. ICM-Pro User Guide v.3.8 (MolSoft LLC, USA, 2018)

